# ISG15 is secreted through gasdermin D pores after NLRP3 inflammasome activation

**DOI:** 10.64898/2026.12.23.775859

**Authors:** Mudassir S. Ali, Nor Alamery, Shuchen Feng, Yun Sang Tang, Chris Ka Pun Mok, Edward M. Campbell, Susan C. Baker, Prabhodh S. Abbineni

## Abstract

Interferon-stimulated gene 15 (ISG15) is a ubiquitin-like protein known for being conjugated to host and viral proteins to promote an antiviral state inside the cell. In addition to its intracellular roles, ISG15 is also secreted, but the mechanism of secretion and its extracellular function remain largely undefined. Because ISG15 is a cytoplasmic protein lacking an endoplasmic reticulum (ER)-targeting signal peptide, we hypothesized that it may be secreted via an ER-Golgi-independent unconventional protein secretion (UcPS) pathway. One such pathway is triggered by inflammasome activation, which activates caspase-1 mediated processing of gasdermin D (GSDMD) to generate an N-terminal fragment, GSDMD-NT, that assembles into pores at the plasma membrane and allows for cytoplasmic protein secretion. Here, we evaluated ISG15 secretion from bone marrow derived macrophages stimulated with lipopolysaccharide (LPS) or with LPS plus nigericin or ATP to activate the NLRP3 inflammasome. We report that ISG15 secretion required NLRP3 activation and did not occur in GSDMD-knockout macrophages. Using RNA-seq and cytokine bead array analyses of macrophages stimulated with recombinant ISG15, we observed upregulation of multiple pro-inflammatory pathways. These studies demonstrate that ISG15 can be secreted via GSDMD pores and that extracellular ISG15 can stimulate a pro-inflammatory response in macrophages. These findings provide new opportunities to investigate how secreted ISG15 contributes to acute and chronic inflammation.

## Introduction

Interferon stimulated gene 15 (ISG15) is a ubiquitin like molecule that can be covalently conjugated to cellular substrates via a dedicated E1-E2-E3 enzyme cascade referred to as ISGylation [1,2]. This intracellular conjugation is known to regulate host defense by modulating antiviral effector function, protein stability, and innate immune signaling pathways [3,4]. In addition to its intracellular conjugated form, free, unconjugated ISG15 accumulates in the cytosol, and can be secreted into the extracellular space following viral, bacterial, and parasitic infection, and following stimulation of innate immune cells with toll-like receptor agonists and type 1 interferons [5]. Secreted ISG15 is proposed to function as an immunomodulatory factor, engaging the integrin LFA-1 [6] to promote pro-inflammatory cytokine production, including induction of IFN-γ from lymphoid cells (reviewed in [7]). Furthermore, extracellular activity of ISG15 is supported by human ISG15 deficiency, which is associated with impaired pathogen induced cytokine responses, and increased susceptibility to mycobacterial infection [8]. Despite growing evidence that secreted ISG15 contributes to host inflammatory programs [5,9], the molecular mechanisms that regulate its secretion are poorly defined. Defining the mechanisms that control ISG15 export and identifying points at which this process can be selectively modulated, will be essential for understanding how extracellular ISG15 shapes inflammatory responses across infectious and inflammatory disease contexts.

ISG15 is a cytoplasmic protein that lacks an ER-targeting signal peptide, thus unlikely to be secreted via the conventional ER-Golgi pathway [10–12]. However, cytoplasmic proteins can be secreted via ER-Golgi independent routes termed “unconventional” protein secretion (UcPS) [13–15]. Previous studies revealed cytoplasmic immunomodulatory factors including the signal-peptide lacking cytokines IL-1β and IL-18 are unconventionally secreted [15]. Broadly, UcPS occurs either through plasma membrane pores, formed by pore-forming proteins such as the N-terminal domain of gasdermin-D which is generated following inflammasome activation [15–19], or via capture of cytoplasmic proteins into vesicular intermediates that fuse with the plasma membrane to mediate extracellular protein release [13,20].

Here, we examined secretion of ISG15 from primary mouse bone marrow–derived macrophages (BMDMs) stimulated with either the TLR4 agonist lipopolysaccharide (LPS) alone to model a pro-inflammatory state, or LPS plus nigericin or ATP to induce NLRP3 inflammasome activation and assembly of pores. We found that inflammasome activation was required for ISG15 secretion from BMDMs and that release occurred through GSDMD-NT pores independently of pyroptotic cell lysis, with secretion ablated in *Gsdmd*-/- cells. Furthermore, RNA-seq and cytokine bead array analyses of macrophages stimulated with recombinant ISG15 revealed induction of multiple pro-inflammatory pathways. Collectively, these findings define a regulated, unconventional secretory pathway governing ISG15 release and support a role for extracellular ISG15 in inflammatory milieus generated by inflammasome activation.

## Materials and Methods

### Ethics statement

All mice were kept in accordance with the ethical standards and guidelines set forth by Institutional Animal Care and Use Committee (IACUC) at Loyola University Chicago, under approved protocol numbers 213819 (to SCB) and 2024009 (to EC). This study did not involve human subjects or identifiable human participant data and therefore did not require review or approval by an Institutional Review Board.

### Cells and reagents

L929 cells used to generate supernatant for differentiating BMDMs were a gift from Dr. Francis Alonzo III (University of Illinois at Chicago). HEK293T cells were obtained from ATCC (ATCC, CRL-3216). The following chemicals were used in the study: nigericin (Cayman Chemical, 11437), ATP (Sigma-Aldrich, A2383), A-286982 (MedChemExpress, HY-107587), glycine (BioRad, 1610717), and lipopolysaccharide (LPS) (Sigma-Aldrich, L2630).

### Bone marrow harvest and differentiation

C57BL/6 mice (strain #: 000664) and *Gsdmd*-/- mice (strain #: 032410) were purchased from Jackson Lab. Tibias and femurs were isolated from euthanized mice and their ends were cut. Bone marrow was collected via centrifugation of the bones at 3000 x g for 5 minutes, and the bone marrow was resuspended in Hank’s Balanced Salt Solution (Gibco) supplemented with 2% FBS.

For differentiation, bone marrow cells were plated at 5,000,000 cells in non-tissue culture treated 100 x 25 mm petri dishes (Fisher-scientific, FB0875711) and differentiated in DMEM (Corning) supplemented with 20% FBS, 30% L929 supernatant, 1% L-glutamine (Cytiva), 1% penicillin/streptomycin (Fisher-Scientific), 1% sodium pyruvate (Corning), 1% HEPES (Cytiva), and 50 µM β-mercaptoethanol (Sigma-Aldrich). Cells were incubated at 37°C in 15 mL media for 3 days, replenished with an additional 10 mL of media, and incubated for another 3 days. Cells were harvested for seeding by incubating in 10 mL cold PBS at 4°C for 30 minutes followed by pipetting to dislodge the cells. Cells were counted and seeded into tissue culture-treated plates for subsequent experiments.

### Plasmids

3×Myc-mISG15 was generated by inserting a synthesized gBlock (IDT) encoding mouse ISG15 into pcDNA3.1(-) with an N-terminal 3×Myc tag [21]. FLAG-mGSDMD-NT was a gift from Judy Lieberman (Addgene plasmid # 80951; http://n2t.net/addgene:80951; RRID:Addgene_80951) [22].

### Recombinant ISG15 (rISG15) purification

A recombinant mouse ISG15 expression construct containing an N-terminal hexahistidine tag was chemically synthesized and cloned into the pcDNA3.1 vector. rISG15 was expressed in Expi293F cells (Gibco, A14527), and secreted ISG15 was purified from culture supernatants by nickel-based immobilized metal affinity chromatography (Ni-IMAC). The purified protein was digested with thrombin (1U/mg protein, room temperature 16-18 hours) to remove the hexahistidine tag and subsequently subjected to size-exclusion chromatography using a Superdex 200 Increase 10/300 GL column (Cytiva, 28-9909-44). Presence of rISG15 in each fraction was determined via SDS-PAGE. Fractions containing rISG15 were pooled, concentrated, and treated with an endotoxin removal kit (Abcam, ab239707). Endotoxin levels were quantified using a commercial endotoxin detection assay (GenScript, L00350) to be < 0.1 EU/µg protein. Protein concentration was determined by absorbance at 280 nm.

### rISG15 treatment and RNA-seq

WT C57BL/6 BMDMs were treated with vehicle or 400 ng recombinant mouse ISG15 (rISG15) for 18 h in serum-free Opti-MEM. Total RNA was extracted using the RNeasy Mini Kit (Qiagen, 74106) according to the manufacturer’s instructions and submitted to the University of Chicago Genomics Facility for library preparation and next-generation sequencing (NGS). RNA-seq libraries were prepared using oligo(dT) selection and sequenced on an Illumina NovaSeq X platform. Differential gene expression analysis was performed using DESeq to compare rISG15-treated and vehicle-treated cells. Differentially expressed genes (DEGs) were visualized using volcano plots, and gene ontology (GO) biological process enrichment was performed.

For kinetic analysis, WT C57BL/6 BMDMs were treated with vehicle or 400 ng recombinant mouse ISG15 (rISG15) for 6, 9, or 12 h in serum-free Opti-MEM. Cells were collected in DNA/RNA shield (Zymo Research, R1200) and sent to PlasmidSaurus. RNA sequencing was performed by Plasmidsaurus using 3′-end RNA sequencing with unique molecular identifiers (UMIs). Reads were quality filtered using fastp (v0.24.0), aligned to the mouse reference genome using STAR (v2.7.11b), and deduplicated using UMIcollapse (v1.1.0). Gene-level expression was quantified using featureCounts (v2.1.1). Differential expression analysis was performed using the quasi-likelihood F-test workflow in edgePython (v0.2.5) with Benjamini–Hochberg FDR correction. Genes were clustered based on their temporal expression profiles, and pathway enrichment analysis was performed for each cluster using the MSigDB Hallmark gene sets (v2025.1).

### rISG15 treatment and cytometric bead array

WT C57BL/6 BMDMs were seeded in triplicate in 24-well plates at 1.0 × 10^6^ cells per well. Cells were treated with either vehicle or 400 ng of mouse rISG15 in serum-free OPTI-MEM for 18 hours. Heat inactivation was performed by boiling undiluted rISG15 at 99°C in thin-walled PCR tubes for 30 minutes in a thermocycler. For drug inhibition, cells were pre-treated with 200 nM A-286982 for 1 hour prior to addition of 400 ng rISG15 for 18 hours. Cell-free supernatants were analyzed using a commercially available 13-plex cytometric bead array (BioLegend, 740622) according to the manufacturer’s instructions.

### TCA precipitation of supernatants from BMDMs and HEK293T cells and generation of whole cell lysates

#### BMDMs

A total of 3 × 10^6^ BMDMs were seeded per well in 6-well plates and allowed to adhere overnight. The following day, cells were washed with PBS and incubated in 700 µL Opti-MEM containing 100 ng/mL LPS for 4 hours, followed by stimulation with 20 µM nigericin for 60 minutes, or with 5 mM ATP for 30-60 minutes. Unless otherwise indicated, LPS priming and nigericin or ATP stimulation were performed in the presence of 5 mM glycine. At the conclusion of the treatment, culture supernatants were collected and centrifuged at 300 × g for 5 minutes at 4°C to obtain cell-free supernatants.

#### HEK293T cells

A total of 9 x 10^5^ HEK293T cells were seeded per well in 6-well plates and incubated overnight. The following day, cells were transfected with 500 ng 3xMyc-mISG15 plasmid DNA and 250 ng FLAG-mGSDMD-NT plasmid DNA using LipoD293 transfection reagent (SignaGen SL100668) in DMEM for 4 hours. Media was replaced with OPTI-MEM in the absence or presence of 10 mM glycine. Culture supernatants were collected 12 hours post-transfection, centrifuged at 300 x g for 5 minutes at 4°C to obtain cell-free supernatants.

Immediately after collecting supernatants, whole cell-lysates (WCLs) from were generated from cells by solubilizing in 300 µL RIPA buffer (50 mM HEPES, 200 mM NaCl, 1% NP-40, 0.1% SDS, 1 mM EDTA, 1X PI cocktail (Goldbio) or Nonidet P-40 (NP-40) buffer (50 mM HEPES pH 7.4, 150 mM NaCl, 1% (vol/vol) NP-40, 1 mM EDTA, 1 × protease inhibitor cocktail). Cells were solubilized overnight while rocking at 4°C, and the lysates were centrifuged at 18,000g for 10 minutes at 4°C. 2X Laemmli sample buffer was added to cleared lysates at 1:1 dilution.

6.1 N trichloroacetic acid (Sigma-Aldrich) was added to the cell-free supernatants at 10% v/v, and the supernatants were incubated overnight at 4°C. The supernatants were centrifuged at 18,000g for 15 minutes at 4°C to pellet the precipitated proteins. After aspirating the supernatant, the pellets were washed with 1 mL ice-cold acetone, and spun again at 18,000g for 5 minutes at 4°C. The wash step was repeated twice more with 500 µL ice-cold acetone. The remaining acetone was dried using a roto-vac at 45°C for 10 minutes, and the dried pellet was resuspended in 48 µL TCA solubilization buffer (4% SDS, 500 mM Tris-HCl pH 8, 25 mM DTT, 1X Laemmli sample buffer). Samples were heated at 95°C for 15 minutes and centrifuged at 15,000g for 5 minutes at RT. SN samples were stored at -80°C until analyzed by Western blotting.

### ISG15 and IL-1β ELISA

A total of 1.5 × 10^6^ BMDMs were seeded per well in 12-well plates in technical triplicates and allowed to adhere overnight. Cells were treated as described above, cell-free supernatants were collected. Commercially available ELISA kits were used to quantify extracellular ISG15 (CircuLex, CY-8091) and IL-1β (Biolegend, 432615).

### Western blotting and antibodies

WCL and SN samples were run on 12% Tris-Glycine gels or Bis-Tris SDS-PAGE gels and transferred to PVDF membranes via semi-dry transfer. Membranes were blocked for at least 1 hour in 5% milk in TBST and then incubated overnight with primary antibody diluted in 5% milk in TBST at 4°C. Membranes were subsequently incubated with HRP-conjugated secondary antibody diluted in 5% milk in TBST at room temperature for 1 hour. Blots were developed using either SuperSignal West Pico PLUS (Thermo Fisher 34580), Femto chemiluminescence reagents (Thermo Fisher 34095) or ECL Western blotting substrate (Thermo Fisher 32209) and visualized using the ProteinSimple FluorChem E System (Bio-Techne) or ImageQuant LAS 4000 Chemiluminescent Image Analyzer (General Electric).

The following primary antibodies were used for Western blots: rabbit anti-GSDMD (1:1000, abcam ab209845), mouse anti-ISG15 (1:1000, Santa Cruz Biotechnology, sc-166755), mouse anti-β-actin (1:5000, Genscript A00702-40), rabbit anti-IL-1β (1:1000, abcam ab9722), mouse anti-caspase-1 (p20) (1:1000, AdipoGen AG-20B-0042-C100), rabbit anti-FLAG (Proteintech, 20543-1-AP), and rabbit anti-Myc (CST, 2278S). The following secondary antibodies were used for Western blots: HRP-conjugated donkey anti-rabbit (1:5000, Jackson ImmunoResearch 711-035-152), HRP-conjugated goat anti-mouse (1:5000, Southern Biotechnology 1010-05).

### LDH assay

Cell-free supernatants from BMDMs were collected by spinning down supernatants at 300g for 5 minutes. The cell-free supernatants were then diluted 1:20 in LDH storage buffer (200 mM Tris-HCl (pH 7.3), 10% glycerol, 1% BSA). A WCL sample was generated via RIPA buffer and diluted 1:20 in LDH storage buffer to obtain a maximum lysis reading. A media-only control diluted 1:20 in LDH storage buffer was used to subtract background from the obtained values. The LDH assay (Promega J2380) was performed according to manufacturer’s instructions. All LDH assays were performed in technical triplicate and luminescence was read via plate reader (Molecular Devices). Percent lysis was calculated as a ratio of the supernatant luminescent readings (minus background) over luminescent readings generated from the WCL sample.

## Results

### ISG15 is secreted following inflammasome activation

We hypothesized that ISG15 is secreted via an unconventional protein secretion (UcPS) mechanism similar to IL-1β since it lacks an ER-targeting signal peptide. To test our hypothesis, we used murine bone marrow-derived macrophages (BMDMs). BMDMs can be stimulated to rapidly express ISG15 and proIL-1β by addition of LPS [23,24]. We evaluated intracellular expression of ISG15 and proIL-1β by Western blotting of whole cell lysate (WCL) and evaluated secreted ISG15 and mature IL-1β by Western blotting of TCA-precipitated conditioned medium supernatant (SN) (**Fig. 1A**). We found that LPS alone induced the expression of ISG15 and proIL-1β, which were detected in the WCLs (**Figs. 1B-D; Lane 2, WCL panel**) but did not result in a detectible amount of ISG15 or IL-1β release into the conditioned medium (**Figs. 1B-D; Lane 2, SN panel**), indicating that TLR4 stimulation alone is not sufficient to trigger release. The addition of nigericin to LPS-primed cells resulted in the expected activation of the NLRP3 inflammasome, as indicated by the cleavage of proIL-1β to mature IL-1β (**Figs. 1B-D, lane 3, WCL panel**), which was associated with the secretion of both ISG15 and IL-1β (**Figs. 1B-D, lane 3, SN panel**).

**Figure 1.**
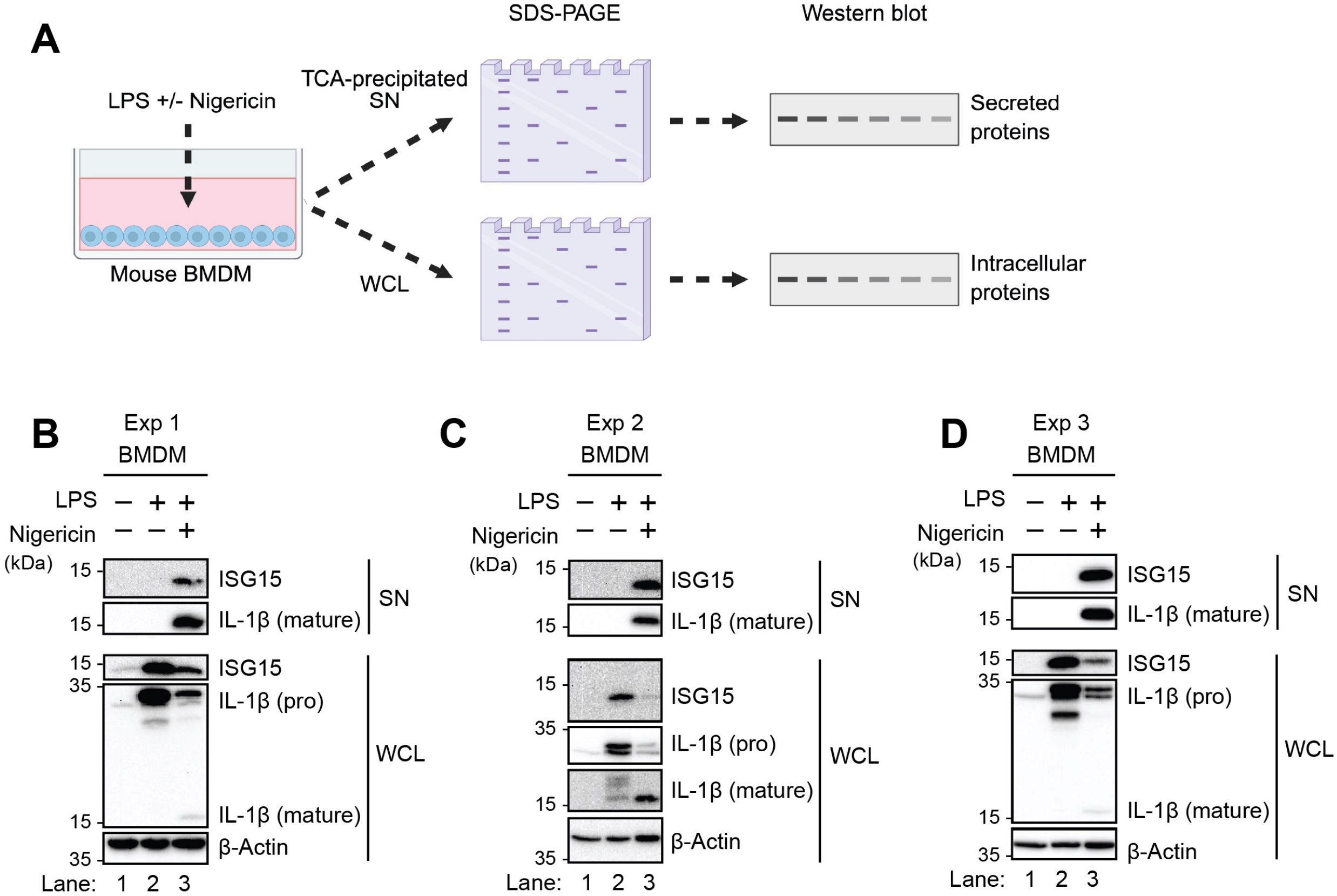
LPS stimulates ISG15 synthesis, and inflammasome activation is required for its secretion. **(A)** Schematic depicting the experimental setup for measuring extracellular ISG15 in the supernatant (SN) via trichloroacetic acid (TCA) precipitation followed by Western blot (WB). Image created with BioRender. **(B-D)** Wild-type (WT) C57BL/6 bone marrow-derived macrophages (BMDMs) were treated with vehicle, lipopolysaccharide (LPS) alone, or LPS followed by nigericin stimulation in serum-free OPTI-MEM. Cell-free SN were TCA-precipitated and whole cell lysates (WCL) were generated and assayed via WB for the indicated proteins. Three independent experiments are shown.

These data indicate that secretion of ISG15 correlates with NLRP3 inflammasome activation, which supports UcPS via generation of N-terminal gasdermin D (N-GSDMD), the pore-forming effector of inflammasome signaling. Building on well-established evidence that N-GSDMD forms plasma membrane pores that mediate the secretion of UcPS cargo proteins such as IL-1β [15,18], we initiated our investigation of ISG15 secretion via the GSDMD pore-mediated UcPS pathway. Accordingly, IL-1β was used as a positive control for our experiments, allowing us to compare ISG15 release to the well characterized GSDMD-mediated secretion of IL-1β.

### ISG15 is secreted independently of pyroptotic cell lysis

We first wanted to determine if the extracellular ISG15 that we detected was the consequence of pyroptotic cell lysis triggered by NLRP3 activation [22]. Previous studies revealed that the addition of glycine delayed pyroptotic cell lysis and the lytic release of cytoplasmic contents [25,26]. We confirmed this inhibition of cell lysis in our system by evaluating the levels of lactate dehydrogenase (LDH) released into the supernatant from LPS/nigericin treated cells cultured in medium alone, or in the presence of 5 mM glycine. The addition of 5 mM glycine to the media resulted in a significant reduction in the release of LDH from LPS/Nigericin stimulated BMDMs (**Fig. 2A**). We found that ISG15 continued to be secreted from BMDMs in the presence of 5 mM glycine, as assessed by ELISA of conditioned medium (**Fig. 2B**) and Western blotting of TCA-precipitated conditioned medium (**Fig. 2C**), indicating the secretion of ISG15 occurs in activated cells prior to cell lysis. The ISG15 concentration in conditioned media was approximately 15 ng/mL after stimulation, a concentration comparable to circulating ISG15 levels reported during inflammatory disease [27].

**Figure 2.**
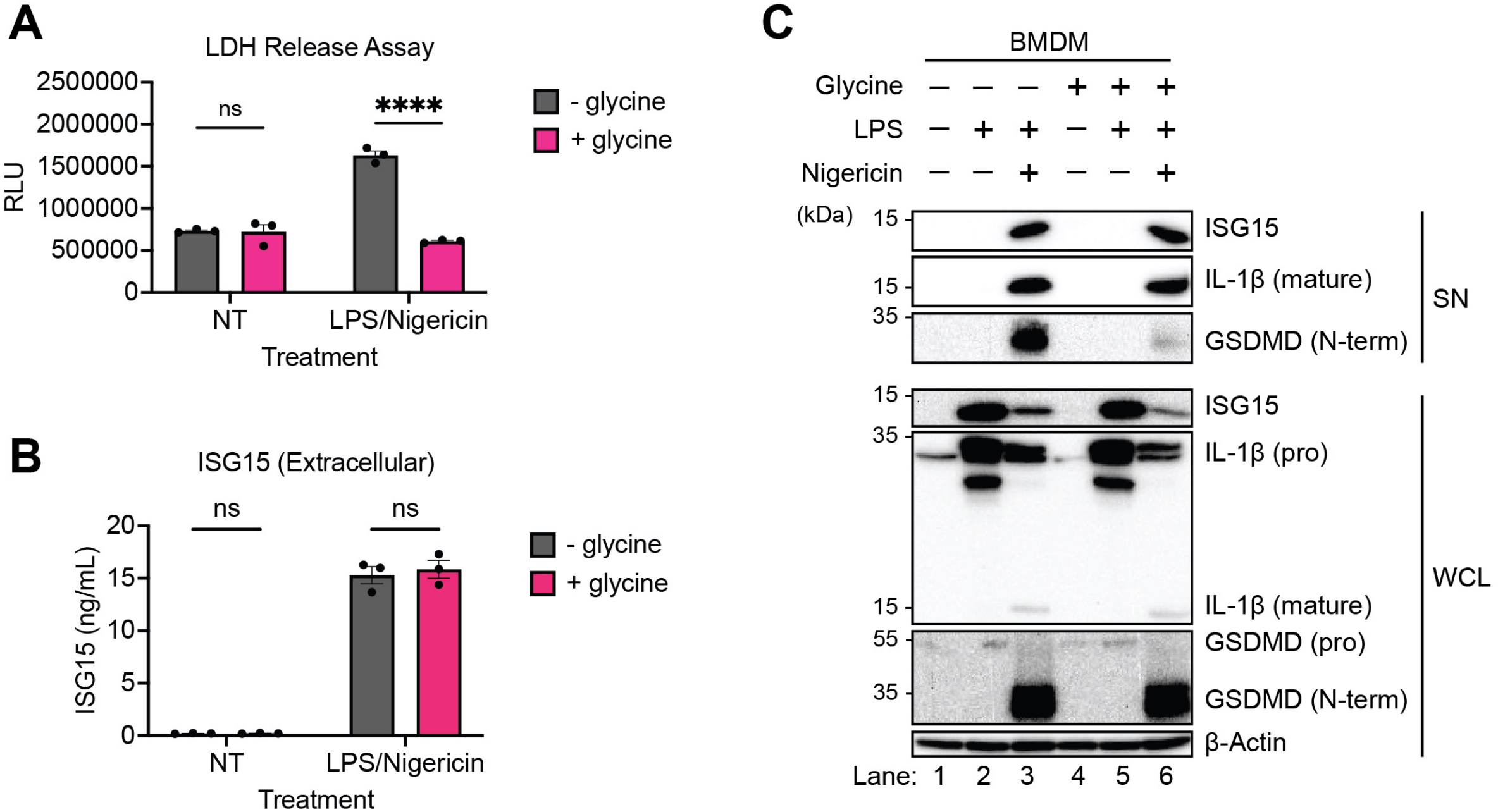
**ISG15 secretion from activated macrophages is independent of pyroptotic cell lysis and is associated with GSDMD cleavage**. (A-B) WT C57BL/6 BMDMs were stimulated with vehicle or LPS followed by nigericin in serum-free OPTI-MEM in the absence or presence of 5 mM glycine. (A) Lactate dehydrogenase (LDH) and (B) extracellular ISG15 were quantified in cell-free SN using a commercially available assay kit and ELISA, respectively. Data are presented as means +/-SEM of technical replicates and were analyzed via two-way ANOVA. (***) p<0.001. (C) WT C57BL/6 BMDMs were stimulated with vehicle, LPS alone, or LPS followed by nigericin in the absence or presence of 5 mM glycine. Cell-free SN were TCA-precipitated, and SN and WCL were analyzed via WB for the indicated proteins. Results are representative of three independent experiments.

### GSDMD is necessary and sufficient for ISG15 secretion

To determine if GSDMD is required for secretion of ISG15, we evaluated secretion of ISG15 from *Gsdmd-/-* BMDMs. We found that GSDMD played a significant role in the secretion of ISG15 and IL-1β from these cells (**Fig. 3A**, compare upper panels of lanes 3 and 6). Furthermore, ELISA analysis detected robust secretion of ISG15 and IL-1β from LPS/nigericin and LPS/ATP treated BMDMs, but not from the *Gsdmd*-/- derived BMDMs (**Fig. 3B-C**).

**Figure 3.**
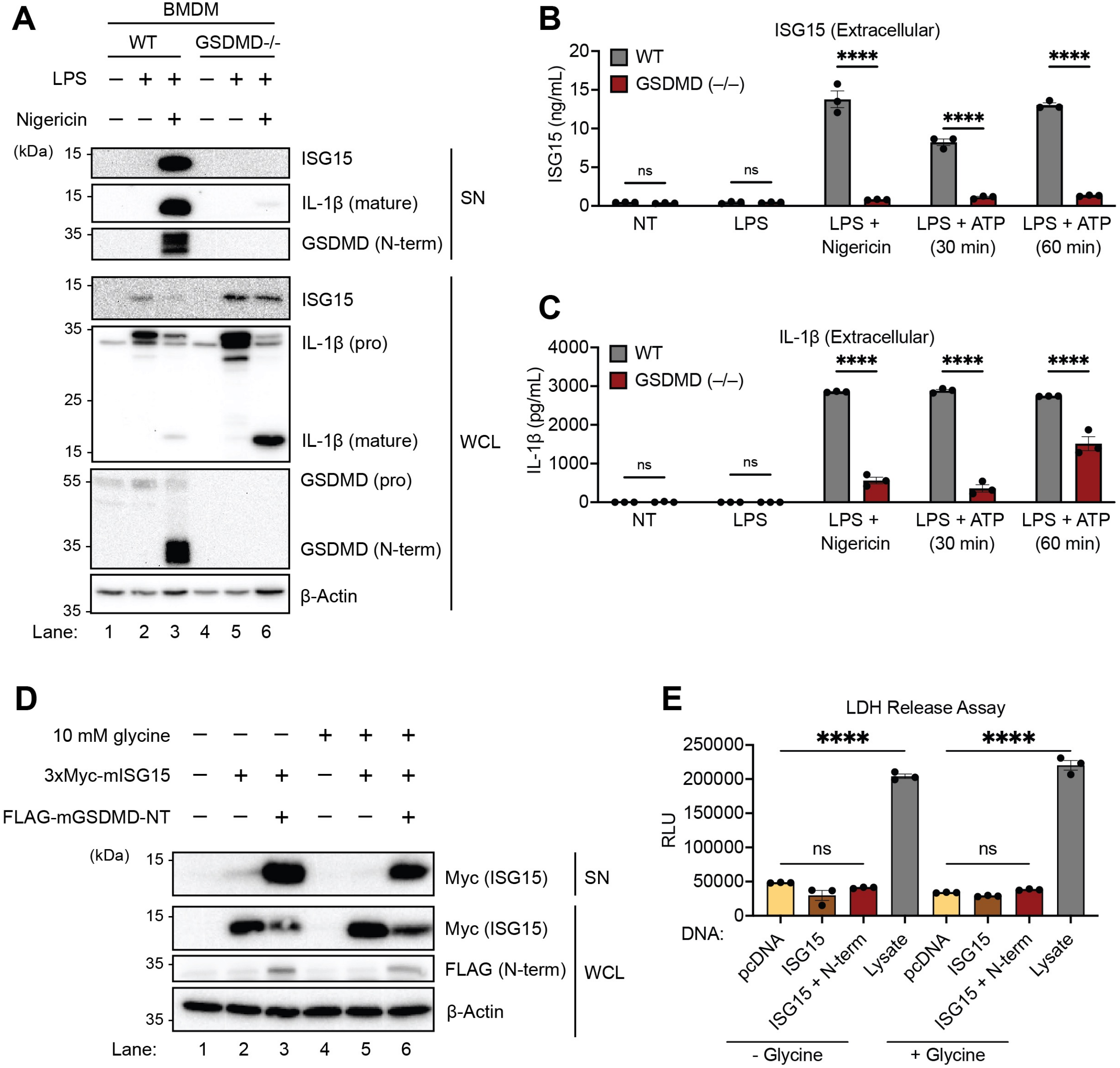
GSDMD is necessary and sufficient for ISG15 secretion from activated macrophages. **(A)** WT or gasdermin D knockout (*Gsdmd-/-*) C57BL/6 BMDMs were stimulated with vehicle, LPS alone, or LPS followed by nigericin in the presence of 5 mM glycine in serum-free OPTI-MEM. Cell-free SN were TCA-precipitated, and WCL were generated. SN and WCL were assayed via WB for the indicated proteins. **(B-C)** WT or *Gsdmd-/-* BMDMs were stimulated with vehicle or LPS followed by nigericin or ATP in the presence of 5 mM glycine in serum-free OPTI-MEM. Cell-free SN were assayed via ELISA for extracellular ISG15 (B) and IL-1β (C). Data are presented as the means +/-SEM of technical replicates and were analyzed via two-way ANOVA. Results are representative of at least two independent experiments. **(D)** HEK293T cells were transfected with the indicated plasmid DNA for 4 hours. Media was replaced with OPTI-MEM and incubated for 12 hours in the absence or presence of 10 mM glycine. Cell-free SN were TCA-precipitated, and WCL were generated. SN and WCL were assayed via WB for the indicated proteins. **(E)** Cell-free SN from (D) were assayed via LDH assay. Data are presented as the means +/-SEM of technical replicates and were analyzed via one-way ANOVA. Results are representative of at least two independent experiments

To determine if GSDMD pore formation is sufficient for ISG15 secretion, we transfected HEK293T cells with the pore-forming N-terminus of murine GSDMD (mGSDMD-NT) in conjunction with murine ISG15 (mISG15). We found that the expression of mGSDMD-NT was sufficient for the release of extracellular mISG15 (**Fig. 3D**, lanes 1-3). To determine if cell lysis contributes to the release of ISG15, we measured levels of LDH in the supernatant and found that there was no detectable cell lysis upon mGSDMD-NT expression (**Fig. 3E**). Consistent with these findings, addition of glycine had no measurable impact on release of mISG15 or LDH into the supernatant (**Fig. 3D**, lanes 1-3; **Fig. 3E**).

Collectively, these results support our hypothesis that ISG15 is secreted by living macrophages through GSDMD pores independent of cell lysis via unconventional protein secretion, which mirrors the well-documented secretion of IL-1β and IL-18 following NLRP3 activation from living macrophages [18].

### Recombinant ISG15 activates pro-inflammatory pathways in BMDMs

To determine the potential function of secreted ISG15, we treated BMDMs with recombinant ISG15 (**Fig. 4A**) or vehicle control and performed RNA-sequencing (**Fig. 4B**). A total of 2466 genes were differentially expressed following treatment with ISG15 (absolute log2 fold change > 1.5 and adjusted p value <0.05 **Fig. 4B**). GO Biological Process enrichment analysis indicated that ISG15 induced a coordinated transcriptional program characterized by enrichment of innate immune response and immune cell proliferation pathways among upregulated genes, whereas genes associated with cell migration were preferentially downregulated (**Supplemental Figs. 1A-B**). To characterize the functional state of macrophages following exposure to rISG15, we assessed the expression of canonical M1-associated, M2-associated, and immunoregulatory genes in the dataset. We observed an upregulation of both M1-associated (e.g., Nos2, Tnf) and immunoregulatory (e.g., Il10, Il1rn) genes, but no induction of canonical M2-associated genes and a modest reduction in Mrc1 expression (**Supplemental Fig. 2**). These data indicate that rISG15 induces a macrophage transcriptional program characterized by the concurrent expression of proinflammatory and immunoregulatory genes rather than a canonical M1 or M2 polarization state.

**Figure 4.**
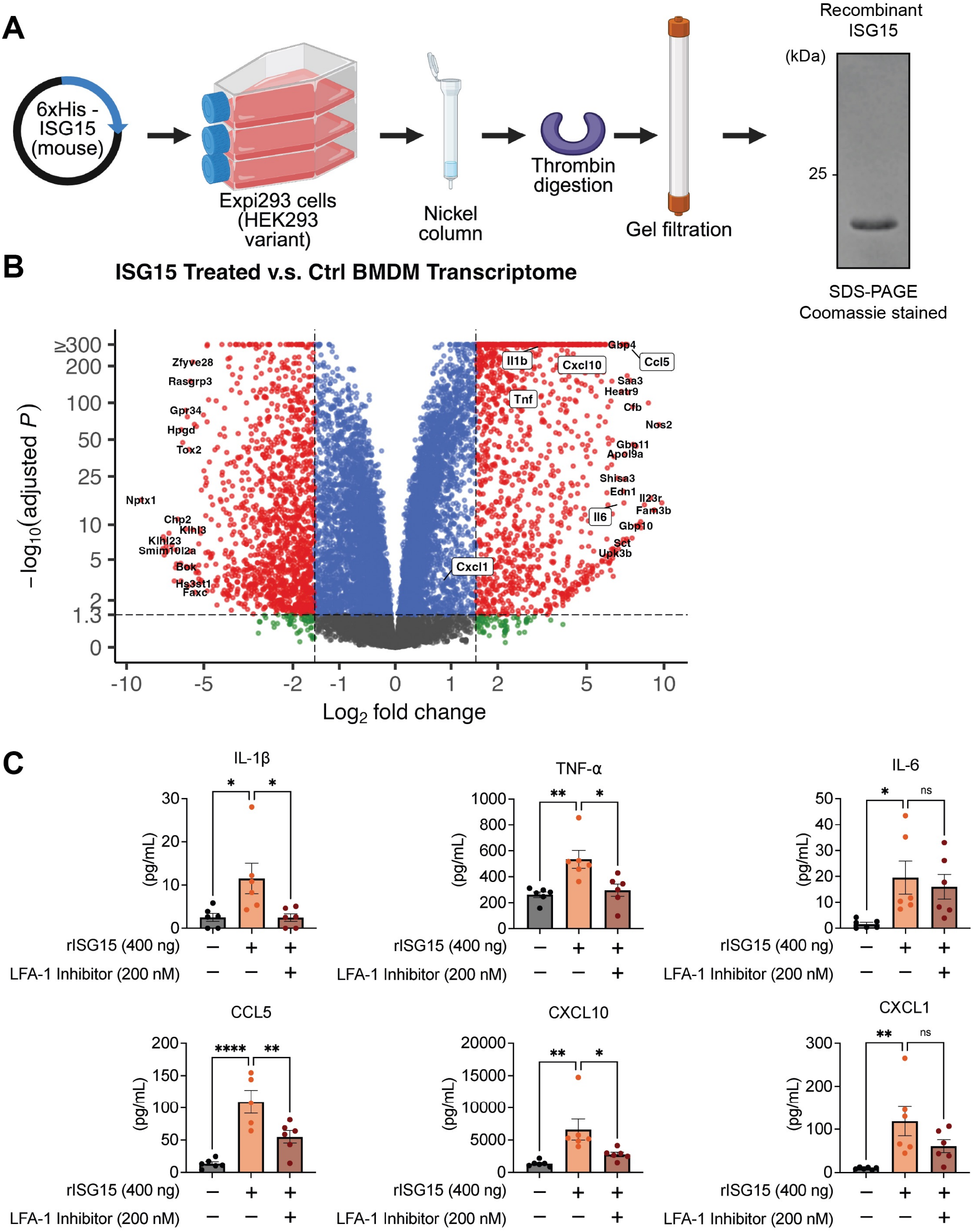
Treatment of macrophages with recombinant ISG15 promotes a pro-inflammatory and immunoregulatory phenotype. **(A)** Schematic depicting purification strategy for recombinant ISG15 (rISG15) and validation of protein size via Coomassie-stained SDS-PAGE. Diagram was created using BioRender. **(B)** WT C57BL/6 BMDMs were treated in triplicate with vehicle or rISG15 for 18 hours in serum-free OPTI-MEM. RNA was extracted, libraries were prepared using oligo-dT selection, and samples were sequenced on an Illumina NovaSeq X. Differentially expressed genes (DEGs) are visualized in a volcano plot comparing rISG15-treated and vehicle-treated cells. Transcripts encoding proteins tested in (C) are boxed. **(C)** C57BL/6 BMDMs were treated in triplicate with 400 ng of rISG15 in serum-free OPTI-MEM in the absence or presence of 200 nM LFA1 inhibitor A-286982 for 18 hours. Cell-free SN were analyzed using a cytometric bead array by flow cytometry. Other cytokines tested showed no significant increase compared with vehicle-treated cells: IFN-γ, CCL2, IL-12, GM-CSF, IL-10, IFN-β, and IFN-α. Data are presented as mean +/- SEM of technical replicates pooled from two independent experiments. Data were analyzed via one-way ANOVA. (*) p<0.05; (**) p<0.01; (****) p<0.0001; (ns) not significant.

To determine if ISG15 promotes pro-inflammatory cytokine release in addition to the induction of transcriptional changes, we performed cytokine bead array analysis (**Fig. 4C**). We report that ISG15 induced the release of the pro-inflammatory cytokines IL-1β, TNF-α, IL-6, as well as the chemokines CCL5, CXCL10, and CXCL1 (**Fig. 4C**).

ISG15 has been reported to signal through the LFA-1 receptor on NK cells and T cells to induce IFN-γ secretion [6]. To test whether cytokine release in BMDMs was also dependent on LFA-1 activation, we treated BMDMs with the LFA-1 inhibitor A-286982 prior to treating with rISG15 [28]. We found that there was a significant decrease in IL-1β, TNF-α, CCL5, and CXCL10 with LFA-1 inhibition (**Fig. 4C**). However, IL-6 and CXCL1 were not significantly reduced by inhibition of LFA-1 (**Fig. 4C**). Heat-inactivation of rISG15 significantly reduced all cytokine induction (**Supplemental Fig. 3A**). These results point to a role for LFA-1 and other potential receptors in mediating the pro-inflammatory effects of ISG15 in BMDMs.

To understand the kinetics of the response to ISG15 signaling, we treated BMDMs with rISG15, collected RNA at 6, 9, and 12 hours post-stimulation, and performed RNA-sequencing. Hallmark pathway enrichment revealed a time-dependent increase in pathways including the type I and type II IFN-response and TNF signaling, along with a time-dependent decrease in pathways including the unfolded protein response (**Supplemental Figs. 4A-B**). Together, these data indicate that ISG15 induces a sustained inflammatory transcriptional response in macrophages accompanied by changes in the expression of genes involved in cell cycle regulation and proteostasis. Further work is needed to understand the role of ISG15 in modulating myeloid cell responses during inflammation.

Together, these findings indicate that extracellular ISG15 induces both pro-inflammatory and immunoregulatory responses in macrophages and raise the possibility that macrophage-derived ISG15 functions as an autocrine signaling molecule, similar to other UcPS cargo such as HMGB1 [29].

## Discussion

While signal peptide–dependent ER-Golgi-mediated secretion is a well-established regulator of inflammatory responses [30,31], accumulating evidence indicates that “leaderless” cargos secreted via UcPS pathways are also critical drivers of innate immune activation and inflammation [14,19]. UcPS mechanisms mediating IL-1β release and its extracellular signaling have been extensively studied, given their broad impact on infectious, metabolic, and autoimmune disease pathogenesis [32]. However, these same pathways may also facilitate the secretion of additional UcPS cargos. Systematic characterization of their release mechanisms and extracellular functions will further our understanding of the inflammatory milieus that shape diverse disease states.

This study reveals for the first time a mechanism for ISG15 secretion from hyperactivated, living macrophages. Our results document that NLRP3-inflammasome activation drives ISG15 secretion through GSDMD-NT pores, where it can then exert a pro-inflammatory effect on macrophages (**Fig. 5**). Since the discovery of extracellular ISG15 and its potential as an immunomodulatory cytokine-like molecule [33–35], the mechanism(s) of ISG15 secretion had remained elusive. Our findings that NLRP3 inflammasome activation results in ISG15 secretion through GSDMD pores independent of cell lysis add ISG15 to the growing list of GSDMD-secreted proteins that include IL-1β and IL-18 [15,19].

**Figure 5.**
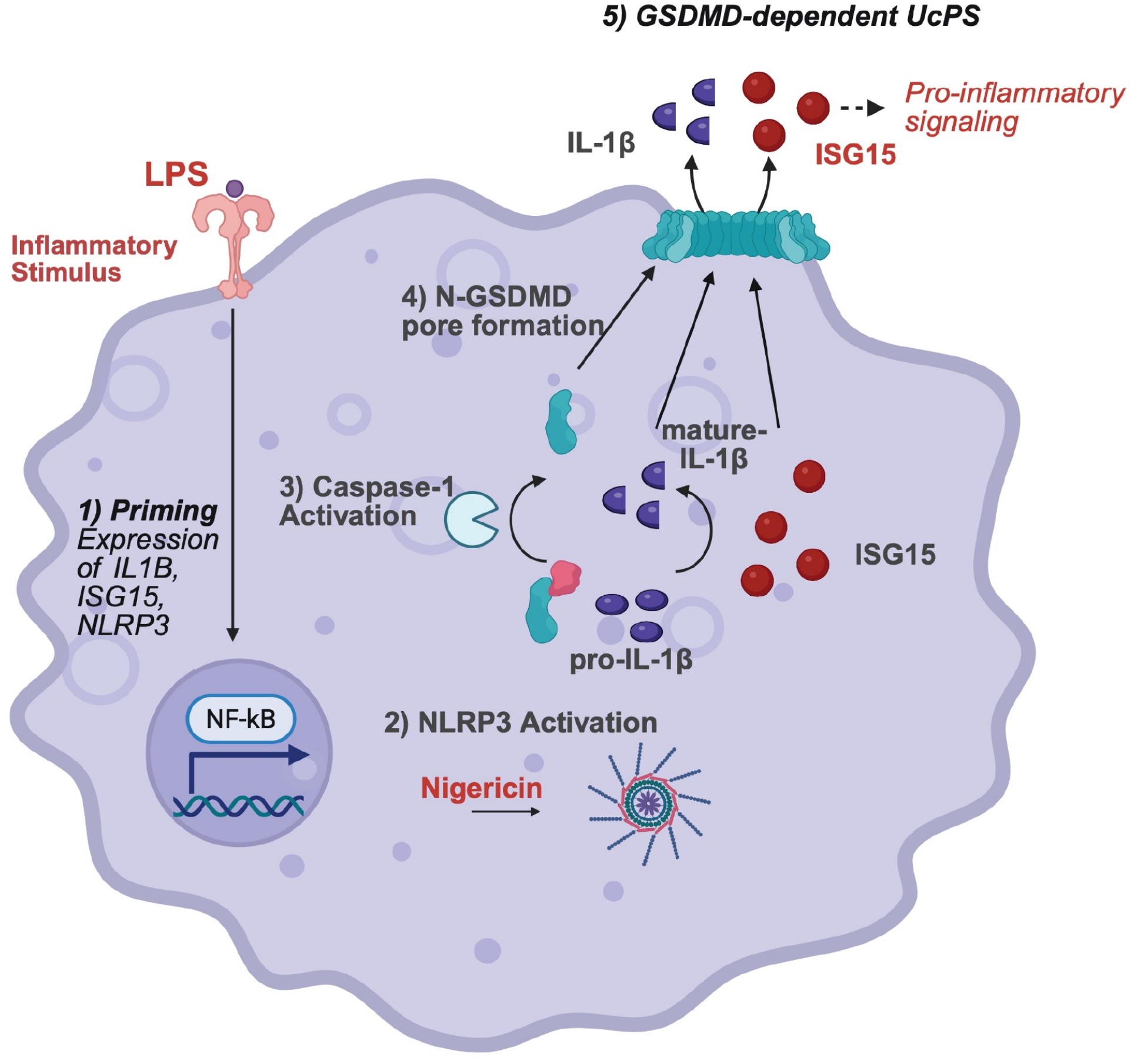
Current understanding of the mechanism of ISG15 secretion from activated macrophages. 1) Priming of cells with inflammatory stimuli (LPS) leads to the synthesis of molecules, including pro-IL-1β and ISG15, as well as inflammasome proteins. 2) Treating LPS-primed cells with nigericin leads to assembly of the NLRP3 inflammasome and activation of caspase-1 3) caspase-1 cleaves pro-IL-1β into mature IL-1β and GSDMD into the pore-forming N-GSDMD fragment. 4) N-GSDMD forms pores in the macrophage plasma membrane, 5) allowing the unconventional secretion of mature IL-1β and ISG15. Diagram was created using BioRender.

A recent study reported that extracellular ISG15 accumulation following prolonged LPS or IFN-β stimulation of THP-1 macrophages was reduced by disulfiram and suggested a role for GSDMD in ISG15 release [36]. However, because this conclusion relied primarily on pharmacological inhibition, and disulfiram has pleiotropic effects beyond inhibition of GSDMD pore formation [37,38], whether GSDMD directly regulates ISG15 release remained unclear. Here, genetic loss of *Gsdmd* markedly impaired ISG15 secretion following inflammasome activation, while glycine-mediated protection from osmotic lysis preserved ISG15 release. Together, these findings provide direct evidence that GSDMD pores mediate ISG15 secretion from living macrophages independently of terminal cell lysis.

NLRP3 activation is a common downstream consequence of diverse bacterial and viral infections [39]. NLRP3 activation contributes to monogenic autoinflammatory syndromes driven by gain-of-function mutations, and has established roles in metabolic disease [40] and age-associated inflammation [41,42]. Our findings suggest that extracellular ISG15 may contribute to the amplification of inflammation across a broad spectrum of disease states. Future work should define the functional consequences of extracellular ISG15, including its potential to act synergistically with IL-1β in shaping inflammatory signaling and pathology.

Prior work demonstrated that ISG15 binds and activates the integrin receptor LFA1 on T and NK cells, promoting their activation and microbicidal function [6]. However, both our data and published studies indicate that ISG15 also acts on myeloid populations, including macrophages [43], peripheral blood mononuclear cells [44], and dendritic cells [45]. The ISG15 receptor usage across these cell types remains poorly defined. Our data indicate that rISG15 signals through LFA-1 on BMDMs to induce a pro-inflammatory response but leaves open the possibility that other receptors may be involved in mediating some of the pro-inflammatory effects of extracellular ISG15 (**Fig. 4C**). Defining receptor usage in vivo will be critical to defining the role of secreted ISG15. ISG15 neutralizing antibodies have been described [9] and will be valuable tools to examine its function. Indeed, defining how ISG15 alters cytokine production, myeloid activation, and leukocyte recruitment will be important for understanding its role within the inflammatory milieu.

One important role of extracellular ISG15 is to stimulate human lymphocytes to produce IFN-γ during vaccination with *Mycobacterium bovis Bacille Calmette-Guérin* (BCG) [8]. Interestingly, previous work has linked BCG infection of THP-1 macrophages with NLRP3 inflammasome activation and pyroptosis [46,47]. Considering our findings, it is thus possible that the mechanism of extracellular ISG15 release during BCG challenge is through GSDMD pore formation. More work is needed to determine which cells are involved in ISG15 secretion leading to IFN-γ production during BCG challenge.

One prior study reported that rISG15 induced an M2-like, immunosuppressive polarization of macrophages [43]. Our work indicates that rISG15 induces a M1-associated and immunoregulatory phenotype (**Supplemental Fig. 2**). Differences between that study and the present work may reflect the source of the recombinant protein, *E. coli*–expressed ISG15 versus the HEK293 cell–derived ISG15 used here. Further work is needed to characterize the context in which extracellular ISG15 enables an M1- versus immunoregulatory versus an M2-associated phenotype in vivo.

Given the focus on macrophages in this work, more work is needed to define whether other cells secrete ISG15 in response to inflammatory stimuli and, if so, by what mechanism(s). Previous work has shown that granulocytes are a major producer of extracellular ISG15 [8]. This same study found ISG15 to be localized in secretory granules within the granulocytes, implicating these granules in the extracellular release of ISG15. It is possible that granulocytes such as neutrophils facilitate the release of ISG15 independently of plasma-membrane GSDMD. This would correspond with previously published work that neutrophils can secrete IL-1β independently of GSDMD pore formation on the plasma membrane [48]. Extracellular vesicles (EVs) may be another form of extracellular ISG15 release independent of GSDMD pore formation, as seen with epithelial cell-derived IL-1β [49]. Furthermore, trans-Golgi network (TGN)-mediated secretion of IL-1β [50] and vesicular release of IL-1β [51] have also been observed in monocytes. Whether these pathways contribute to ISG15 secretion in these cell types warrants further investigation. Newly developed mass spectrometry-based secretome analysis approaches provide a high-throughput method for probing UcPS and can be applied to genetic knockout cells to identify pathway-specific protein release [52–54].

Overall, our results reveal that ISG15 can be secreted from macrophages through GSDMD-NT pores following inflammasome activation. By placing ISG15 on the same list as IL-1β and IL-18, our work highlights the importance of studying the role of extracellular ISG15 within various inflammatory contexts.

## Acknowledgements

We thank Dr. Zachary Resko for his TCA precipitation protocol that was instrumental in this work. We thank Dr. Dorothy Sojka and her lab for their initial help in harvesting mouse bone marrow. We thank Dr. Gary Dorn for assistance with the *Gsdmd*-/- mice from which we harvested bone marrow.

## Author Contributions

This study was conceptualized by MSA. Experiments were designed by MSA, PSA, and SCB. The recombinant ISG15 was generated by CKPM and YST. Experiments were performed by MSA, NA, SCB and PSA who investigated the mechanisms of ISG15 secretion from mouse macrophages. Results were analyzed by MSA, NA, SF, YST, CKPM, PSA, and SCB. MSA wrote the initial draft of the manuscript, and all authors edited the manuscript.

## Funding for this study

Funding of the study was provided by SCB and PSA. Funding for this study was from Loyola University Research Funding Committee and Program Development Fund (to SCB), and Loyola University Chicago Startup Fund (to PSA).

---

**Supplemental Figure 1.**
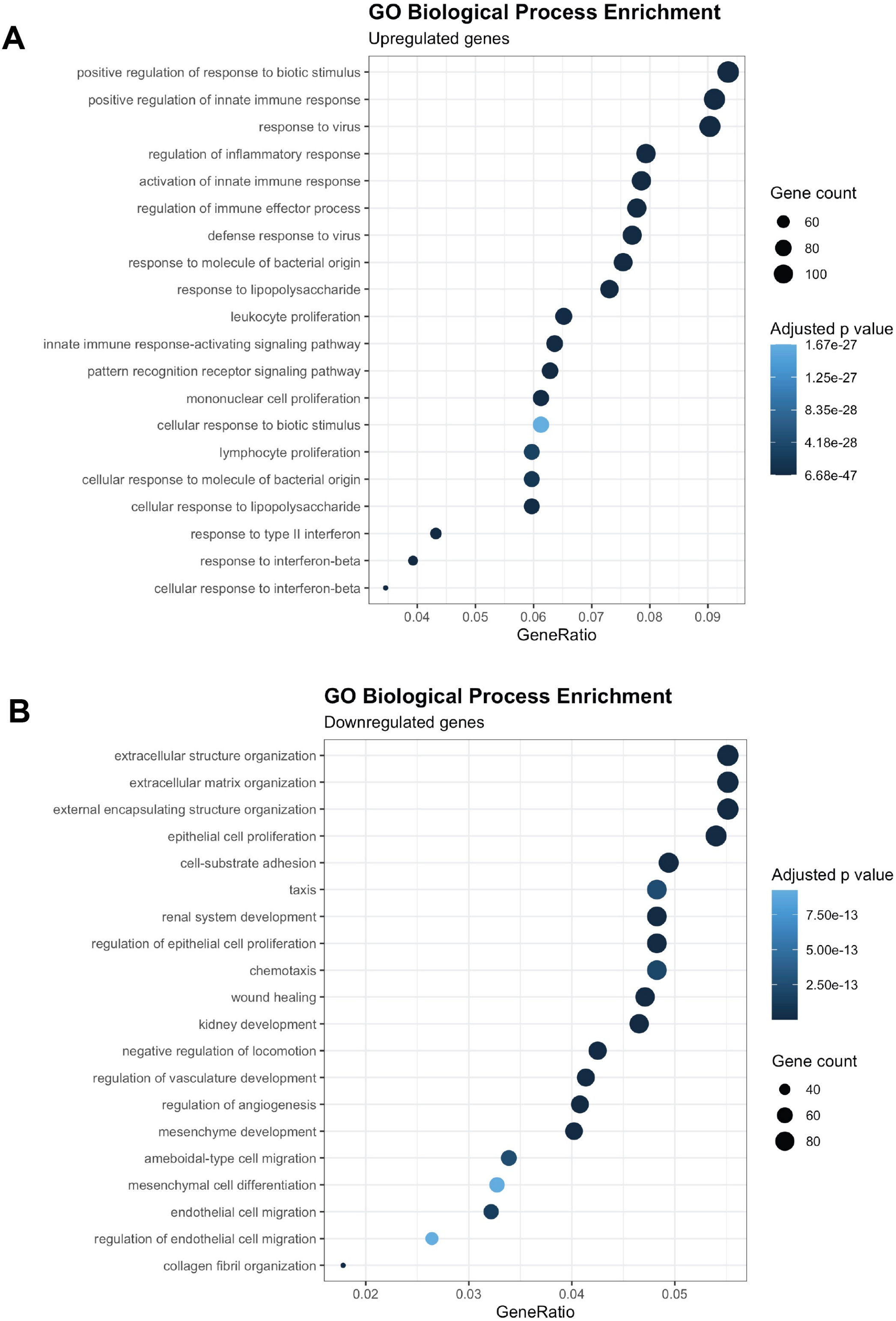
Gene ontology (GO) biological process enrichment of DEGs. **(A)** GO biological process enrichment analysis of upregulated genes. **(B)** GO biological process enrichment analysis of downregulated genes. Dot size represents the number of genes associated with each biological process, while color indicates the adjusted p value. Gene ratio represents the proportion of DEGs associated with each biological process.

**Supplemental Figure 2.**
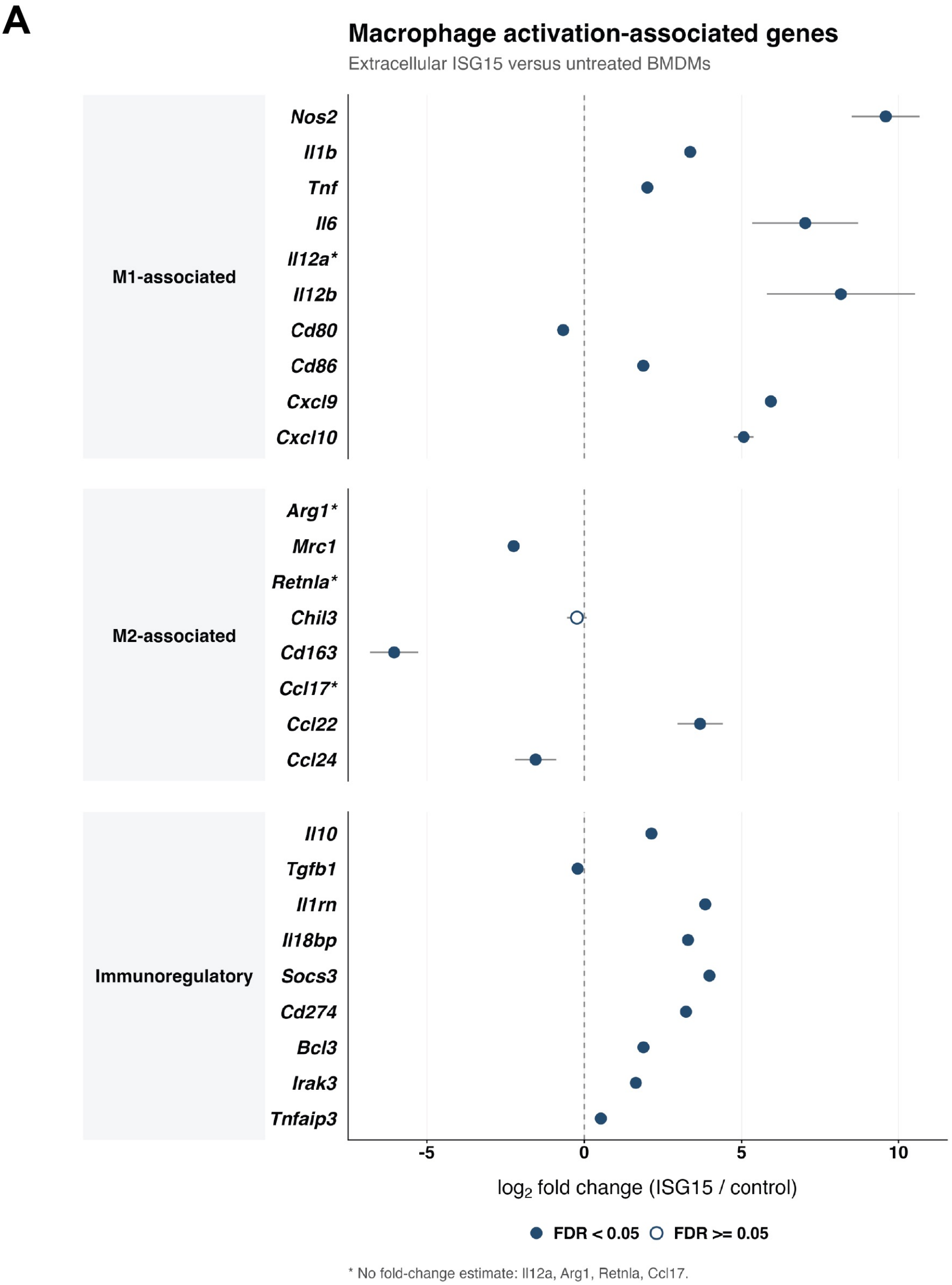
Macrophage activation-associated genes regulated by rISG15. BMDMs were treated with rISG15, and their transcriptional profiles were compared with those of untreated controls using RNA-seq. To assess the functional state of these macrophages, we examined the expression of curated sets of M1-associated, M2-associated, and immunoregulatory genes. rISG15 treatment increased the expression of M1-associated and immunoregulatory genes, whereas the expression of M2-associated genes was modestly reduced or remained unchanged. Log2 fold changes relative to untreated controls are displayed on the x-axis, and individual genes within each curated gene set are displayed on the y-axis. Genes for which fold changes could not be estimated due to undetectable transcript levels are indicated by an asterisk (*).

**Supplemental Figure 3.**
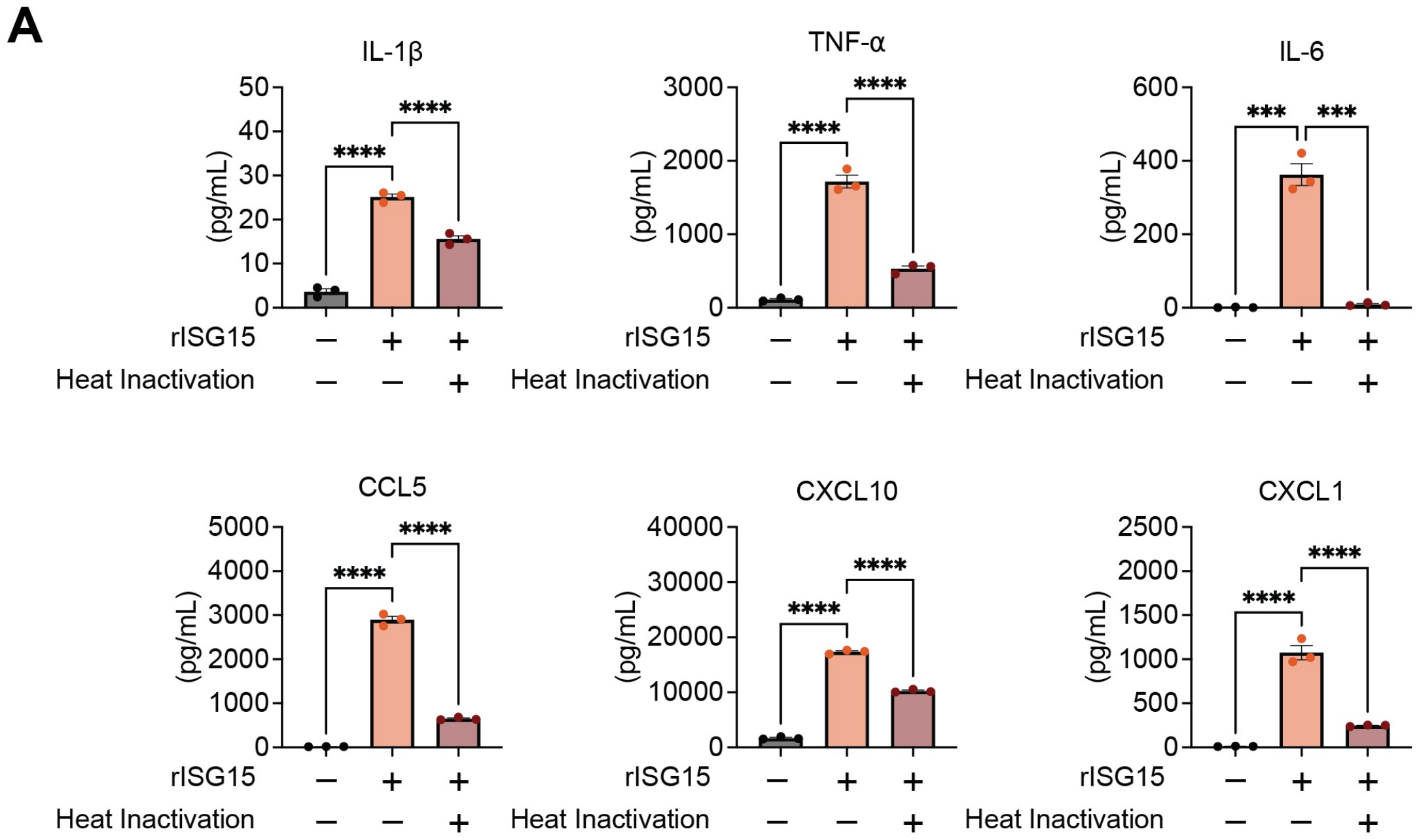
Heat inactivation of rISG15 abrogates its function. **(A)** Undiluted rISG15 was heat inactivated at 99°C for 30 minutes. C57BL/6 BMDMs were left untreated or treated with 400 ng of either heat-inactivated or non-heat-inactivated rISG15. Cells were incubated at 37°C for 18 hours. Cell-free SN were analyzed using a cytometric bead array by flow cytometry. Data are representative as mean +/- SEM of technical replicates. Data were analyzed via one-way ANOVA. (*) p<0.05; (**) p<0.01; (ns) not significant.

**Supplemental Figure 4.**
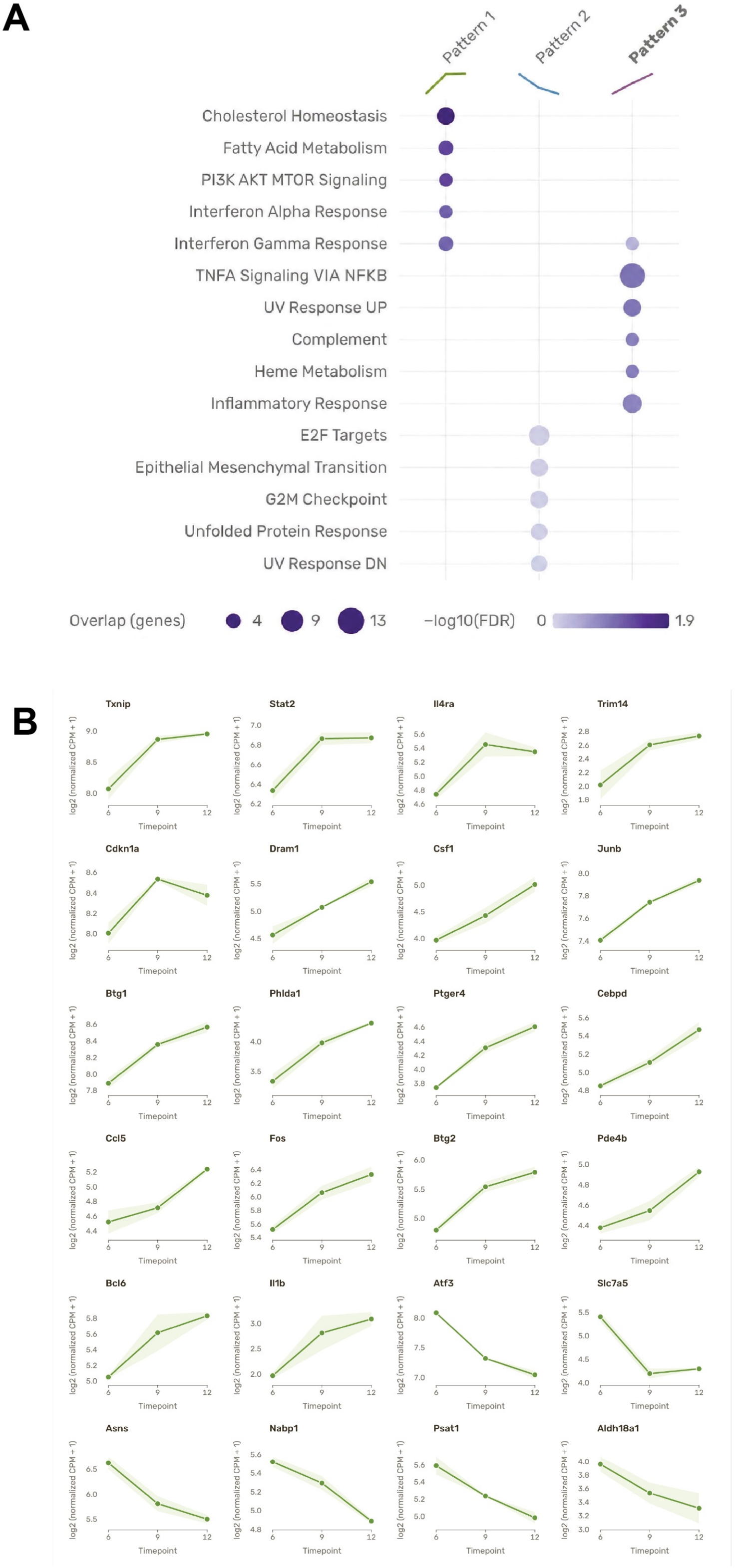
Kinetics of the transcriptional response to rISG15. (A) Hallmark gene set enrichment analysis of genes exhibiting the indicated temporal expression patterns following rISG15 treatment. Dot size represents the number of overlapping genes, and color indicates enrichment significance (−log₁₀ FDR). (B) Expression of representative genes at the indicated times following rISG15 treatment, expressed as log₂(normalized CPM + 1). Lines represent the mean of three replicates, and shaded regions indicate ±1 SEM.

